# Cations modify interactions between the glycosaminoglycans hyaluronic acid, chondroitin and dermatan sulfate, and fibroblast growth factors

**DOI:** 10.64898/2026.12.14.773910

**Authors:** Yong Li, Oliver McClurg, Dunhao Su, Shuji Chang, Li Zheng, Cong Pan, Edwin A. Yates, David G. Fernig

## Abstract

Cations are known to bind heparin and heparan sulfate, two structurally-related members of the glycosaminoglycan (GAG) family of polysaccharides, and to modify their conformation and molecular dynamics. This is evident from manifold spectroscopic and other physico-chemical studies, and in some instances results in an altered cell signalling capacity. We have investigated the binding of some common physiological cations, Na+, K+, Ca2+, Mg2+, Cu2+, Zn2+, to other members of the GAG polysaccharide family, hyaluronate (HA), chondroitin sulfate (CS) and dermatan sulfate (DS), to determine whether this also influenced their interactions with proteins and subsequent biological activities. Circular dichroism spectroscopy indicated that the binding of some of these cations altered GAG conformation. Furthermore, binding of Zn2+ and Cu2+ ions to HA, CS and DS induced distinct changes in protein stability (measured by differential scanning fluorimetry) in fibroblast growth factors (FGFs) 2, 4 and 10 (FGF sub-families 1,4 and 7, respectively) and, in the case of FGF2, also altered its secondary structure (by CD). Intriguingly, the Zn2+ coordinated form of DS partially inhibited the FGF2-stimulated proliferation of rat mammary fibroblasts, whereas HA, CS and DS in their native states had no such effect. The results extend the ability of certain cation/GAG combinations to alter conformation, protein interactions and biological activity to the wider GAG polysaccharide family with broad implications for their biology.

## Introduction

The glycosaminoglycan (GAG) polysaccharides, the carbohydrate component of O-linked proteoglycans are key components of the extracellular space. Three GAGs, heparan sulfate (HS), chondroitin sulfate/dermatan sulfate (CS/DS) and keratan sulfate (KS) are synthesised in the Golgi while one, hyaluronic acid (HA), is generated by a plasma membrane embedded synthase (reviewed (Alotaibi *et al*. 2024)). A very large body of evidence demonstrates that these polysaccharides regulate many aspects of cell communication in multicellular animals, through the combined control of soluble effector, and mechanical signalling (Alotaibi *et al*. 2024). Many studies concern the interaction of the hundreds of protein ligands with HS and how this influences their diffusion and signalling functions ((Ori, Wilkinson, and Fernig 2011, Nunes *et al*. 2019, Sandoval *et al*. 2020) and reviewed (Gomez Toledo *et al*. 2021, Alotaibi *et al*. 2024)). The other GAG polysaccharides are considered to have more limited protein interactomes, which is ascribed to the unique structural features of HS, it being the most structurally complex of the GAGs, though it has been noted that mechanical signalling often involves complex networks of multiple GAGs and proteins (Milz, Benjamin, and Putz 2005, Gilbert, Bonnet, and Blain 2021).

To varying extents, the GAG polysaccharides are all anionic, hence in physiological conditions must be associated with the prevalent cations and, indeed, the potential for varied cations to bind and alter the properties of anionic GAG polysaccharides in solution has long been recognised (Farber, Schubert, and Schuster 1957, Ascoli, Botré, and Liquori 1961, Dunstone 1962). Subsequent work included studies, for example, of the titration of cations into heparin employing optical rotation (Grant *et al*. 1992b, 1992a) and potentiometric titration (Grant, Long, and Williamson 1992), while NMR spectroscopy demonstrated differences in the binding of common cations with heparin (Rabenstein, Robert, and Peng 1995). Hence, the ability of cations to influence GAG structure is well-established. These investigations established collectively that the physico-chemical properties of GAG polysaccharides were driven in subtly varying ways by their interactions with diverse cations, resulting in distinct conformations and degrees of flexibility, rather than interactions being characterised by blanket ion-exchange properties. Indeed, in the case of heparin the initial binding of Cu (II) ions in solution has been shown to be selective for one specific site, comprising the ring oxygen and carboxylate group of the IdoA residue, the glycosidic oxygen, and the 6-O-sulfate of the adjacent glucosamine residue (Rudd *et al*. 2008). In this way, the geometry of the binding site accommodates the coordination sites of the Cu^2+^ ion, forming a well-defined four-fold planar arrangement, two more distant sites being occupied by water to complete the 6-fold coordination of the ion; an arrangement that gives rise to four unambiguous z-components in the EPR spectrum.

Broadly, the ability for cations to alter the conformation of heparin/HS could be attributed to changes in several inter-dependent parameters, that include the geometry of the glycosidic linkage between adjacent sugar resides in the polysaccharide, changes in hydrogen bonding patterns, altered ring conformation (^4^C_1_, _1_C^4^ chairs or ^2^S_0_ skew boat for example) of the substituent sugars, as well as the orientation of *exo*- disposed functional groups such as (primary) hydroxyl or carboxylates.

Unlike proteins and poly-nucleic acids, many polysaccharides (and carbohydrates more widely) lack useful chromophores with which they can be followed during separation processes, or through which conformational changes can be tracked. The carboxylate group and its geometry is, therefore, of particular interest in relation to GAG polysaccharides, since alternate sugar residues comprise a uronic acid (properly, a *uronate*, since under physiological conditions, they are salts) in all members of the GAG family with the exception of KS. One technique that is sensitive to subtle changes in conformation and electronic disposition around the carboxylate is circular dichroism (CD) spectroscopy and its synchrotron-based counterpart, synchrotron radiation circular dichroism (SRCD). The CD signal is the difference in absorbance between left and right circularly polarised light in the far UV region (conventionally, *ca.* 250-180 nm) consisting of contributions from π to π* and n to π* electronic transitions in the carboxylate and also from N-acetyl groups, although these latter, planar amides, vary less in conformational terms. Thus, CD can be employed as a chiral sensitive probe of GAG polysaccharides in solution to investigate conformational changes, particularly around the carboxylate groups. These changes encompass both altered sugar ring conformation (e.g. chair, boat or skew-boat forms) and the glycosidic linkage torsion (dihedral) angles, termed φ and ψ, and defined by (e.g. in the 1-4 linked, heparin and HS polysaccharides, as O5-C1**-**O_g_-C4’ and C1-O_g_-C4’-C5’) adjacent to the uronate residues. In the case of heparin and its chemically modified derivatives, this approach reported distinct SRCD spectra among eight systematically modified heparins, each in seven distinct cation forms (Rudd *et al*. 2007).

For selected examples, these were investigated further by means of NMR spectroscopy and changes in their ability to support cell proliferation through fibroblast growth factor (FGF) signalling in BaF cells were established. The BaF cells are an experimental cell system (interleukin-3 dependent mouse B-lymphocytes) in which endogenous HS production is absent and with which one selected FGF receptor isoform (here FGFR1c) has been transfected. It was found that cation binding to these modified heparin derivatives altered both their global molecular flexibility, changing T_2_ relaxation times, as well as altering the detailed conformation of the repeating disaccharide units and the glycosidic bonds, evinced through distinct nOe interactions between protons across the sugar ring or between hydrogen atoms of sugar rings across glycosidic linkages (Guimond *et al*. 2009, Rudd, Skidmore, Guimond, Cosentino *et al*. 2009). Furthermore, whereas the 2-*O*-de-sulfated derivative could not support FGF2/FGFR1c signalling, when coordinated to Cu (II) ions it gained this ability; a property that could not be reproduced by the addition of free cations alone. Thus, for heparin derivatives, the coordination of cations was sufficient to alter the signalling capability of the polysaccharide co-factor in a cellular system.

It was also clear that the distinct nature of the CD spectra may enable analysis of GAG mixtures or help identify particular GAG forms in solution (Buffington *et al*. 1977, Rudd *et al*. 2007, Matsuo *et al*. 2009, Rudd, Skidmore, Guimond, Cosentino *et al*. 2009) and CD has been applied to differentiate low molecular weight heparins (Rudd, Skidmore, Guimond, Holman *et al*. 2009). Furthermore, the interactions between these cation forms of heparin with well-characterised binding proteins, fibroblast growth factors (FGFs) resulted in distinct structural outcomes and altered signalling through the fibroblast growth factor-receptor tyrosine kinase system for FGF1 (Rudd *et al*. 2007) and FGF2 (Guimond *et al*. 2009), but the principle of altering the function of the HS co-receptor extends across the FGF signalling system generally (Xu et al., 2012; Li et al., 2016). For example, Cu^2+^ coordinated heparin binds selectively FGF9 over FGF7 (Xu et al., 2012), whereas FGF20 interacted more effectively with divalent cation (Ca^2+^, Zn^2+^, Cu^2+^) coordinated heparin than with heparin (predominantly Na^+^) itself (Li *et al*. 2016).

The detailed mechanisms, at the molecular level, by which cation forms of GAG polysaccharides are able to interact with the FGF signalling proteins and their receptors are complex. In the case of FGF1, an ability to stabilise (as determined by differential scanning fluorimetry (DSF)) the protein correlated with the ability to signal, without any consistent conformation (as judged by CD spectroscopy) emerging. In contrast, it was necessary to conserve the conformation of FGF2 (again, judged by CD) for signalling to be supported (Rudd *et al*. 2010).

The discovery that cation coordination could not only alter the protein binding properties of model heparin-derived polysaccharides, but also the ability of these polysaccharides to engage in cell signalling led us to consider whether this might also extend to the other GAGs with fundamental implications for their biology. Consequently, we prepared CS, DS and HA coordinated to a number of physiologically relevant cations. CD spectroscopy revealed that cation coordination did, indeed, alter the solution structure of these GAGs. As examples of paracrine FGFs from different subfamilies, we employed FGF2 (FGF1 sub-family), FGF4 (FGF4 sub-family) and FGF10 (FGF7 sub-family) as probes for protein binding and demonstrated that cation coordination, particularly, but not exclusively with Zn^2+^ and Cu^2+^, enabled the GAGs to bind to one or more of the FGFs and in the instance of the Zn^2+^ form of DS was able to attenuate the FGF2 stimulated growth response of rat mammary (Rama) 27 fibroblasts. Thus, cation coordination can alter substantially the structure and the biological activity across the GAG polysaccharide family and may broaden the documented activities of GAGs considerably.

## RESULTS and DISCUSSION

### Cation coordination altered the solution structure of CS, DS and HA

We prepared six cation coordinated forms of CS, DS and HA and acquired CD spectra for each. The benchtop CD instrument used enabled the acquisition of CD spectra from ∼185-190 nm, but did not allow measurement as far into the UV as synchrotron-based instruments e.g., (Matsuo *et al*. 2009, Rudd, Skidmore, Guimond, Cosentino *et al*. 2009). It is also important to note that, uniquely within the GAG family, HA is only heterogeneous in size, not in saccharide content. This contrasts with heparin/HS and CS/DS species, for which distinct sources exhibit very different average sulfation patterns, e.g., 4-*O* and 6-*O* sulfation in CSA/C mixtures and variations in composition in heparin between animal sources (Naggi *et al*. 2016, Tovar *et al*. 2016, Devlin *et al*. 2023). The distinct composition of the same class of GAG gives rise to differences in CD spectra (Rudd, Skidmore, Guimond, Holman *et al*. 2009) and, furthermore, variation between sources and batches contributes to variation in spectra for studies employing a range of techniques (Rudd *et al*. 2007, Matsuo *et al*. 2009, Rudd, Skidmore, Guimond, Cosentino *et al*. 2009).

The untreated HA sample exhibited a plateau from the start of the spectrum which extended to ∼195 nm and a trough at 210 nm (Fig. 1A; Fig S1 has the spectra split into panels for clarity). This is consistent with spectra observed previously (Buffington *et al*. 1977, Matsuo *et al*. 2009). A notable difference with the spectrum of heparin (Rudd *et al*. 2007) is the absence of a clear peak at the lower wavelength of 190 nm, though the trough at 210 nm is the same for both GAGs. The monovalent cation (Na^+^, K^+^) coordinated forms of HA had very similar spectra to the parental polysaccharide, though the trough was more pronounced for the K^+^ form of HA. (Fig. 1A). In contrast, the spectra of the divalent cation (Mg^2+^, Ca^2+^, Zn^2+^, Cu^2+^) coordinated forms of HA differed in the intensity of the initial plateau and the trough at 210 nm, though, with the exception of the Mg^2+^ cation form, which has a shoulder at 190 nm, the positions of these features did not change appreciably (Fig. 1A).

**Figure 1.**
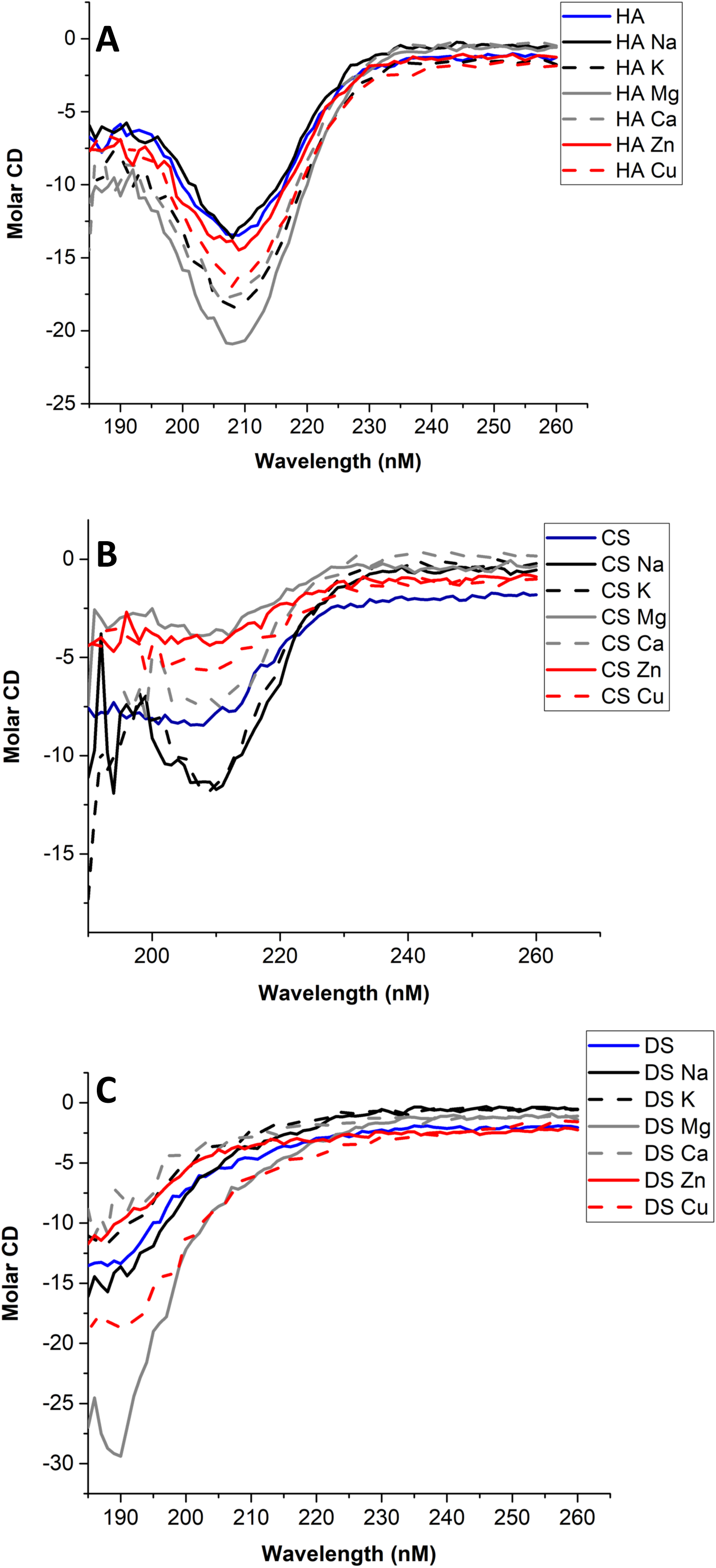
CD spectra of different cation forms of GAGs. CD spectra were acquired on a J-1100 spectrometer between 180 and 260 nm of six cation forms (Na^+^, K^+^, Ca^2+^, Mg^2+^, Cu^2+^, Zn^2+^) of HA, DS (both 2 mg/mL) and CS (6 mg/mL) in phosphate buffer.

The CD spectrum of untreated CS differed from that of HA and heparin, in that there were no marked peaks or troughs (Fig. 1B. Fig. S2 has the spectra split into panels for clarity). Thus, following a plateau 185 nm-∼200 nm, there was then a rise to a plateau that started at around 205 nm. At shorter wavelengths, only accessible on a synchrotron CD beamline and using only specific solvents systems or in vacuum, the edge of a major peak is apparent at ∼160 nm (Matsuo *et al*. 2009, Rudd, Skidmore, Guimond, Cosentino *et al*. 2009). Cation coordination had some effect on the CD spectrum of CS. Thus, both Na^+^ and K^+^ CS exhibited a peak at around 200 nm, followed by a trough at 210 nm and then a rise to the same plateau observed in the parental polysaccharide. The Ca^+^ form of CS was more similar to the parental polysaccharide, with a hint of a sharp peak at 200 nm. In contrast, the CD spectrum of Mg^2+^ CS exhibited only a small difference between the initial and the final plateau. The CD spectra of Zn^2+^ and Cu^2+^ CS were in between that of Na^+^ CS and the parental polysaccharide, with an indication of a peak at 200 nm in place of a plateau (Fig. 1B).

The CD spectrum of DS rose from 190 nm to reach a plateau at ∼ 230 nm (Fig. 1C, Fig. S3 for spectra split into panels), although the initial plateau /trough below 190 nm is better defined in synchrotron acquired data (Matsuo *et al*. 2009, Rudd, Skidmore, Guimond, Cosentino *et al*. 2009). While the Na^+^ coordinated DS had a spectrum similar to that of the parental polysaccharide, the spectra of all the other cation derivatives of DS differed in the intensity and shape of the trough at 190 nm (Fig. 1C). Similarly to measurements made previously, Ca^2+^ DS had a less intense trough than untreated DS at 190 nm (Fig. 1C; (Rudd, Skidmore, Guimond, Cosentino *et al*. 2009)) and with Zn^2+^ DS, the trough was not discernible with a benchtop CD instrument. The spectrum of Cu^2+^ DS was similar in shape to that of the parental DS, but the trough was lower, and with Mg^2+^ there was a very clear trough at 190 nm, rather than a plateau, which was very much lower than seen with DS itself.

These data demonstrate that coordination of metal cations by HA, CS and DS can alter their conformation, evinced by changes in amplitude of spectral features, and in some instances, changes in the profile of the spectra. This in turn will change the spatial disposition of the sulfates of CS and DS and the carboxylate groups in all three GAGs, which are the key sites of interaction of GAG binding proteins (Rudd, Preston, and Yates 2017, Gomez Toledo *et al*. 2021, Alotaibi *et al*. 2024). In addition, the metal cation may provide a new site of interaction for a protein, as has been demonstrated with FGF1 and FGF2, which bind immobilised Cu^2+^ affinity chromatography supports (Shing 1988). Therefore, we tested whether the cation coordinated CS, DS and HA could bind three FGFs, FGF2, FGF4 and FGF10. These growth factors were chosen as probes, as they are well characterised HS-binding proteins, whose interactions with these GAGs prior to cation coordination has been determined (Li et al., 2016; Uniewicz et al., 2010; Xu et al., 2012).

### DSF analysis of interactions of FGF2, FGF4 and FGF10 with cation coordinated GAGs

DSF measures the melting temperature of a protein. As in our previous work, the point of inflection in the curve of fluorescence versus temperature was used to determine the melting temperature of FGF2, FGF4 and FGF10 (Li et al., 2016; Uniewicz et al., 2010; Xu et al., 2012). The protein melting temperature (T_m_) was then converted to a ‘relative stabilizing effect’, in which changes in melting temperature are reported normalised to the melting temperature of the protein alone (set to 0) and in the presence of heparin (set to 1). FGF2 was very weakly stabilised by DS, but not by HA or CS (Fig. 2A). In contrast, FGF4 was very weakly destabilised by CS, and weakly stabilised by DS, while HA had no effect. FGF10, as previously reported, was very weakly stabilised by CS and considerably stabilised by DS (Fig. 2A), consistent with members of the FGF7 family interacting with these CS species, albeit more weakly than with HS/heparin (Xu et al., 2012; Li et al., 2016). The small differences observed between the present and previous work, the very weak destabilising effect of CS on FGF2 (Xu et al., 2012) and the lack of effect of CS on FGF4 (Li *et al*. 2016), may reflect variations between batches of the polysaccharide.

**Figure 2.**
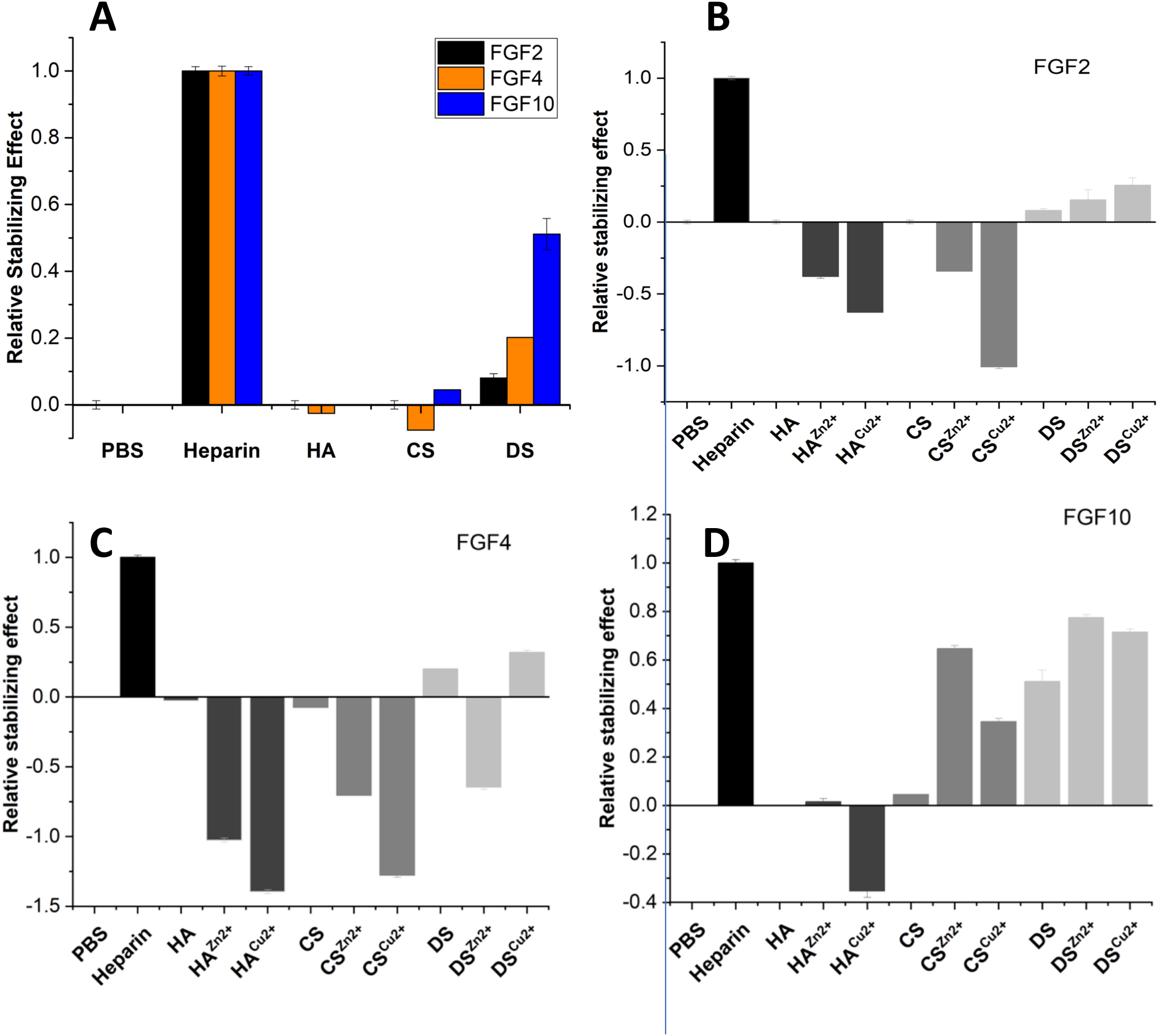
Differential scanning fluorimetry (DSF) analysis of FGF2, FGF4 and FGF10 in the presence of selected cation forms of HA, CS and DS. DSF of 5 µM FGF2, FGF4 and FGF10 were performed in the presence of heparin and two cation forms (Cu^2+^, Zn^2+^) of HA, CS and DS (all 10 µM). The thermal stabilization relative to the PBS control (= 0) and heparin (= 1) was calculated. Results are the mean±SD of triplicates from two experiments. Full dataset including four further cation forms (Na^+^, K^+^, Ca^2+^, Mg^2+^) Figs S4A-C.

Some of the cation forms of HA, CS and DS had a greater effect on the stability of FGF2 than the native polysaccharide (Selected data Fig. 2B, full data Fig. S4A). Of note were the Zn^2+^ and Cu^2+^ forms of HA and of CS, which destabilised FGF2. In contrast, the weak stabilising effect of DS on FGF2 was increased by its Zn^2+^ and Cu^2+^ forms (Fig. 2B). Thus, coordination of these cations enabled an interaction with FGF2, though this may decrease or increase the stability of the protein, depending on the cation/GAG combination.

In the case of FGF4, a broadly similar picture emerged. The Zn^2+^ and Cu^2+^ forms of HA and CS destabilised FGF4 to an even greater extent than was observed with FGF2 whereas a small destabilising effect of CS Ca^2+^ was apparent (Fig. 2C, full data Fig. S4B). In contrast to FGF2, DS Zn^2+^ had a very substantial destabilising effect on FGF4, whereas DS Cu^2+^ was similar to the parental polysaccharide (Fig. 2C).

FGF10 had a weakly destabilising interaction with HA Ca^2+^, and a substantial one with HA Cu^2+^ (Fig. 2D, full data Fig. S4C). Both Na^+^ and K^+^ forms of CS increased somewhat the stabilisation of HA towards FGF10, while CS Ca^2+^ destabilised the protein to a similar extent as HA Cu^2+^ (Figs 2D and S4C). In contrast, the Zn^2+^ and Cu^2+^ coordinated CS species substantially stabilised FGF10, though not to the same extent as heparin (Fig. 2D). The Mg^2+^, Zn^2+^ and Cu^2+^ coordinated CS species substantially stabilised FGF10; the effect of Mg^2+^ CS exceeding that of heparin (Figs 2D and S4C).

The DSF experiments show that cation coordination altered the binding properties of HA, CS and DS. Moreover, in some instances even the three closely related FGFs interacted selectively with a particular cation form of a GAG, e.g., the Zn^2+^ form of HA interacted with FGF2 and FGF4, but not FGF10. In contrast to the interaction of these FGFs with heparin, which always increases the thermal stability of the protein (Li et al., 2016; Uniewicz et al., 2010; Xu et al., 2012), some of the cation forms of HA, CS and DS reduced the thermal stability of the proteins, e.g., FGF2 and CS Cu^2+^. Regardless of the direction of change in stability, these demonstrate an interaction between the FGF and the cation form of the polysaccharide. Thus, cation coordination can bestow upon these GAGs modified protein binding properties.

### Secondary structure changes in FGFs caused by interaction with cation coordinated GAGs

The interaction with heparin has been shown to be accompanied by altered secondary structure of FGFs and, in the case of FGF2, detailed analysis indicates that the secondary structure content of heparin-bound FGF2 more closely resembles that of the crystal structure of the protein (Xu *et al*. 2013). Here, we used CD to follow any changes in the secondary structure of FGF2 caused by binding to a subset of cation-coordinated GAGs that demonstrated changes in the stability of the protein, as determined by DSF.

The benchtop instrument cannot access as short wavelengths as synchrotron radiation CD, so the region below ∼195 nm in which β strands and unstructured regions are most effectively distinguished is subject to uncertainty. Nevertheless, the features of the FGF2 CD spectrum, a peak at around 197 nm, a trough at 205 nm and a plateau starting at around 225 nm were similar to those obtained by synchrotron radiation CD (Fig. 3 and (Xu et al., 2012) ). The analysis of the content of secondary structure of FGF2 was also consistent with previous work, wherein it exhibited a higher proportion of unordered structure than predicted from the X-ray crystal structure (Xu *et al*. 2013). The spectra of FGF2 with HA, CS and DS at a 1:1 molar ratio indicated an increase in disordered structure (Fig. 3). There are a number of reasons why this may be the case. While DSF did not show any change in thermal stability of FGF2 in the presence of these GAGs, this does not necessarily equate with the absence of interactions. For example, combining CD with DSF to study the ability of HS (heparin derivatives) to influence the structure, stability and activity of FGF1, FGF2 and antithrombin III revealed quite distinct properties. In the case of FGF1, thermal stabilisation correlated with activity, while secondary structure was a less stringent requirement. In contrast, FGF2 required consistent secondary structural changes to be induced before signalling could be supported (Rudd et al. (2010)). In the case of antithrombin III, CD identified far more GAG species as binding than did DSF, but only binding that was identified by DSF as increasing the melting point correlated with anticoagulant activity. For antithrombin III, this extended even to non-GAG polysaccharides (Lima Marcelo A. *et al*. 2013). Thus, changes in protein secondary structure are effective predictors of activity in the case of FGF2, but not for FGF1 or antithrombin III. Moreover, the necessity of using a low electrolyte buffer to reduce noise resulting from UV absorbance by the buffer ions means that weak, transient interactions that are not apparent in PBS may play a role, since each polysaccharide is negatively charged. Such interactions may affect the protein structure including those structures accessible to the polysaccharide in solution, which would provide a change in CD, incorrectly assigned in the latter case as to a change in protein structure. Notwithstanding these caveats, it was possible to proceed to examine the effects of cation coordination of the GAGs on the CD spectrum of FGF2.

**Figure 3.**
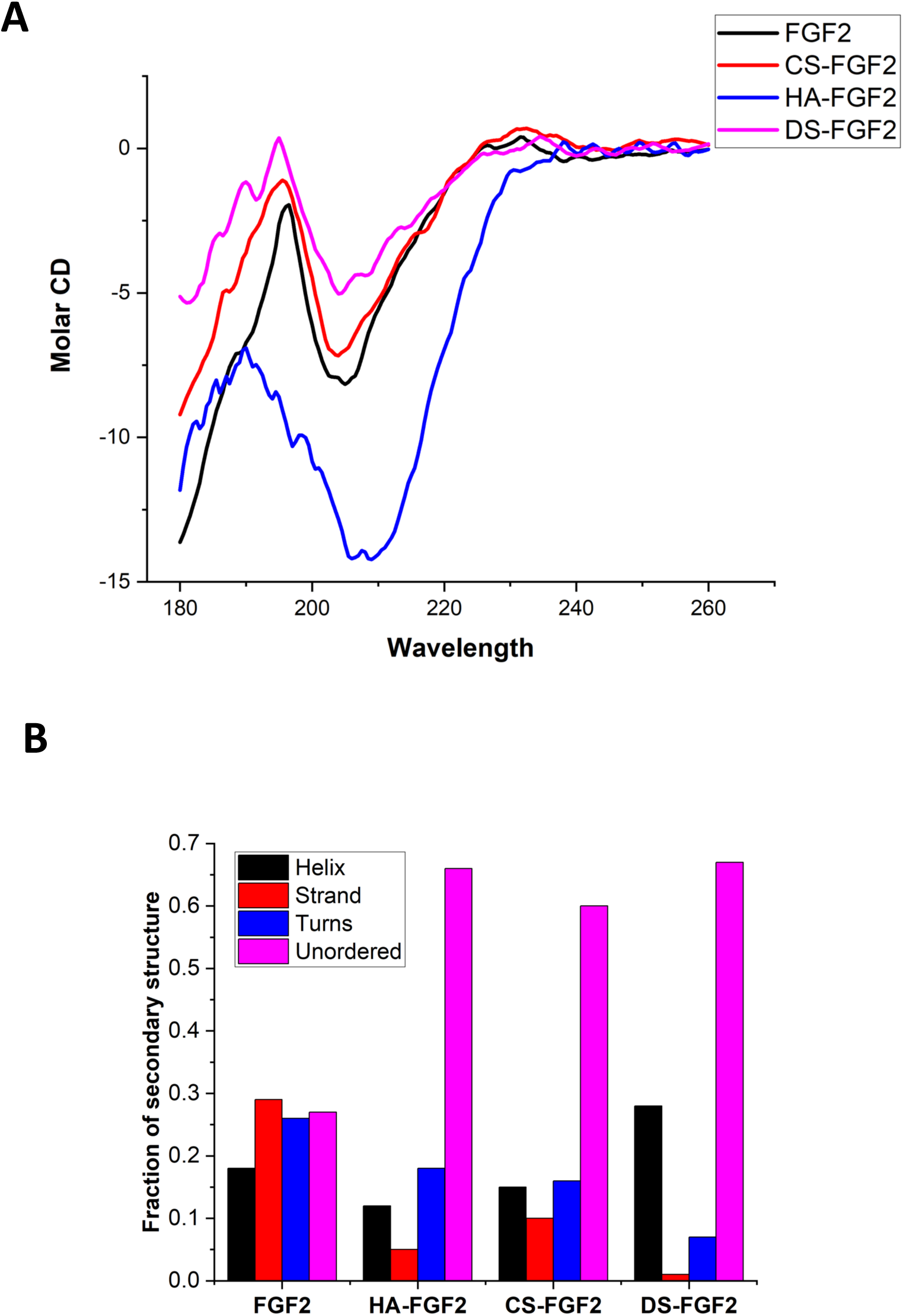
CD spectra of FGF2 in the presence of GAGs. FGF2 (0.5 mg/mL, 27 µM) was incubated for 30 min with HA CS and DS at a molar ratio of 1:1 in 15.3 mM Na_2_HPO_4_, 2.2 mM NaH_2_PO_4_, pH 7.4. CD spectra were then acquired on a J-1100 spectrometer between 180 and 260 nm. The spectrum of the corresponding GAG was subtracted prior to the analysis of secondary structure content using (GitHub, n.d.).

The direction of change of the CD spectra of FGF2 incubated with HA Zn^2+^, and the Cu^2+^and Zn^2^forms of CS and DS compared to that of FGF2 alone was broadly similar. Thus, there was a decrease in the α helical content and the contribution of unordered structure and an increase in β strands and in turns (Fig. 4). In contrast, the trend for FGF2 incubated with HA Cu^2+^ was in the opposite direction. However, given the marked increase in unordered structure observed with FGF2 and the unmodified GAGs, it seems likely that even in the case of HA Cu^2+^, the overall trend is towards a more ordered structure. However, this does not necessarily correlate with an increased stabilisation of the protein (Fig. 2); as noted above DSF and CD do not necessarily correlate.

**Figure 4.**
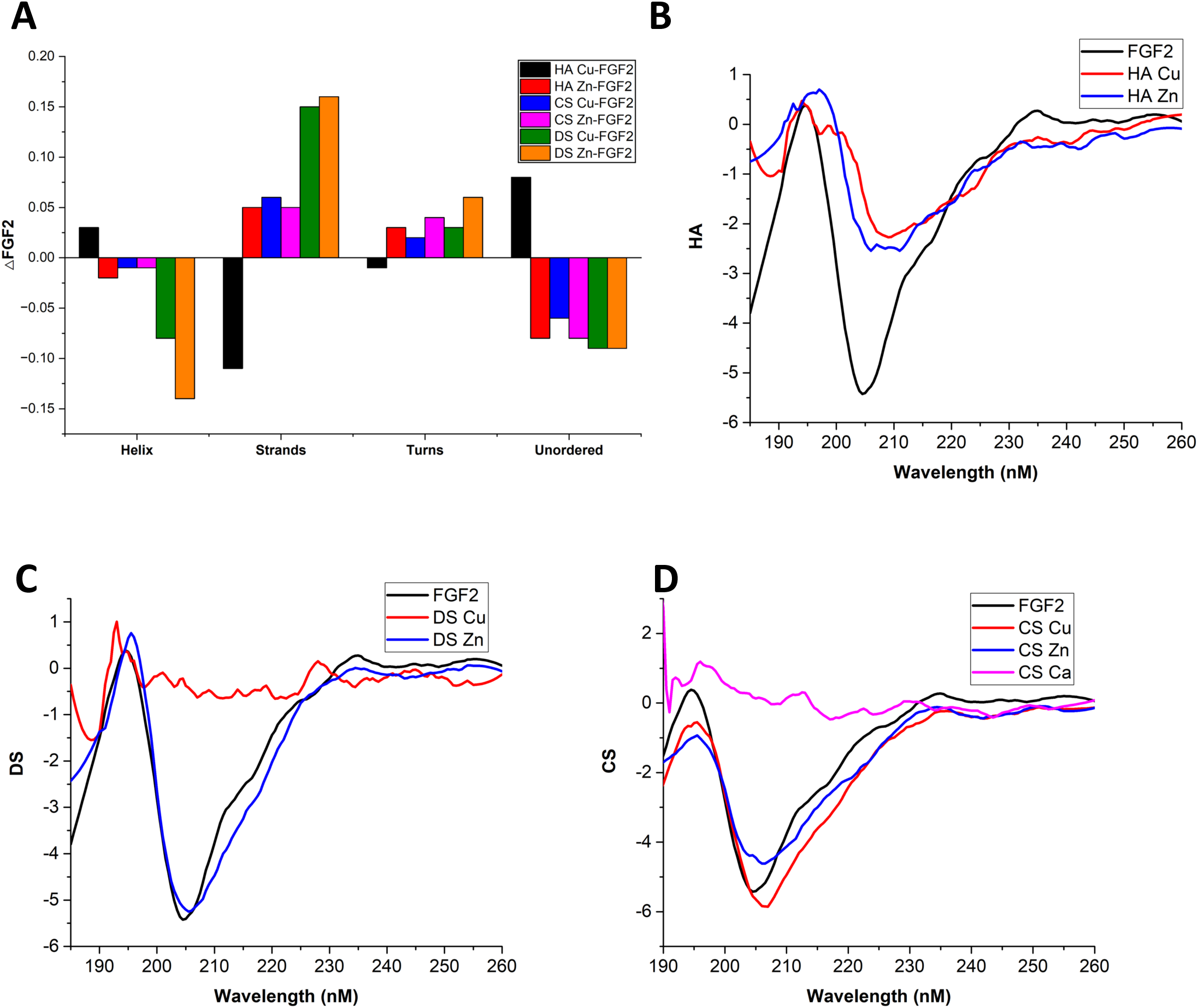
CD spectra of FGF2 in the presence of selected cation forms of GAGs. FGF2 (0.5 mg/mL, 27 µM) was incubated for 30 min with various cation forms of HA CS and DS at a molar ratio of 1:1 in 15.3 mM Na_2_HPO_4_, 2.2 mM NaH_2_PO_4_, pH 7.4. CD spectra were then acquired on a J-1100 spectrometer between 180 and 260 nm and analysed with DichroWebGit, which uses the SELCON3 algorithm (PCDDB [2023] 2026).

### DS Zn^2+^ inhibits FGF2 stimulation of proliferation of Rama 27 fibroblasts

In quiescent Rama 27 fibroblasts, 10 ng/mL FGF2 caused a ∼2- to ∼7-fold increase in the absorbance of reduced MTT, consistent with the known capacity of this growth factor to simulate the proliferation of these cells (Zhu *et al*. 2010). The unmodified GAGs, HA, CS and DS, had no detectable effect on the stimulation of Rama 27 cell proliferation (Figs S5-7). Similarly, most of the cation coordinated forms of these GAGs were without effect (Figs S5-7). This agrees with a large body of earlier work that demonstrated that the ability of a GAG to bind to FGF2 does not predict whether the GAG will have an effect on cell proliferation (e.g., (Rahmoune *et al*. 1998)). The notable exception was DS Zn^2+^, which markedly reduced the proliferation of Rama 27 fibroblasts (Fig 5 and S7). These data demonstrate that even on a cell possessing its full complement of endogenous GAGs, an exogenously-added cation coordinated GAG can modulate the cellular response to a heparin-binding growth factor.

**Figure 5.**
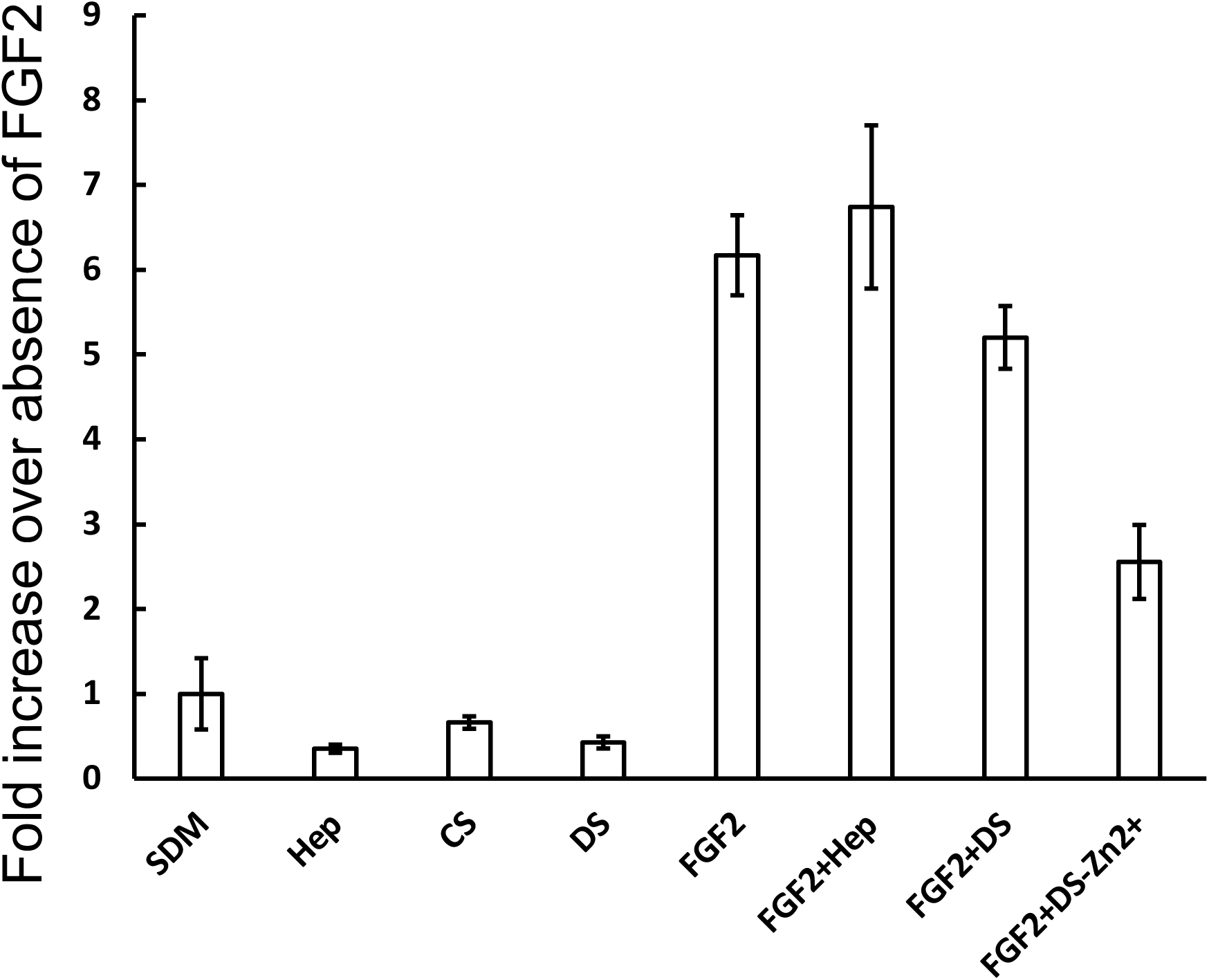
Proliferation of Rama 27 fibroblasts in the presence and absence of DS Zn^2+^. Rama27 cells were cultured for 24 h in 96-well-plates, then washed twice with PBS, and step down medium added, along with the indicated treatments; FGF2 10 ng/mL, GAGs 1 µg/mL. After treatment, 10 µL MTT added to each well and incubated for 2 h. The medium as then aspirated and replaced by DMSO and absorbance was read 30 min later at 540 nm and 640 nm. Results are the mean±SD of triplicates from two experiments. Full dataset Figs S5-7.

## Conclusion

FGFs, and in particular FGF1 and FGF2 are often considered to be the archetypal heparin or HS-binding growth factors. FGF2 binds to heparin, selected heparin derivatives and HS but does not interact significantly with DS or HA. The same applies to FGF4, whereas FGF10 has a documented weak interaction with DS and CS, but not with HS (Xu et al., 2012; Li et al., 2016). The present work demonstrates that cation coordination of these GAGs can bestow new binding properties to DS, CS and HA and in the case of DS Zn^2+^ this inhibits the stimulation of Rama 27 cell proliferation by FGF2. The coordinated cation will have at least one free coordination point through which it can be engaged by relevant side chains on the FGF – this is likely at least for Cu^2+^ forms of GAGs and FGF2, as the latter is known to bind this cation (Shing 1988). Thus, cation coordination increases the protein binding capabilities of GAGs that, due to simpler sulfation and in the case of CS and HA, an absence of iduronate residues that can switch conformation (^1^C_4_ and ^2^S_0_) allowing adaptation to the protein surface, e.g., (Faham *et al*. 1996) otherwise fail to bind.

In broad biological terms, the evolution of sulfated GAG polysaccharides, in contrast to other anions such as phosphates, bestows weaker binding on account of the single negative charge available from the appended sulfate group (Lima M. A. *et al*. 2022). Combined with the geometric constraints imposed by the molecular structure of the GAG polysaccharide, this enables in some instances, a high degree of regioselectivity that is evident in the binding of Cu^2+^ ions to heparin (Rudd *et al*. 2008). Subsequent interactions of cation bound GAGs with proteins are influenced by two related properties; the altered conformation of the GAG and the modified charge distribution that they present.

Whereas the cations tested are all physiologically important, the relevance of the present findings to the *in vivo* situation remains to be elucidated in detail. The transport and regulation of Cu^2+^ and Zn^2+^ involve the metal transporters, metallothionein-I and -II, which bind the endocytic receptor, megalin (low density lipoprotein receptor-related protein; LRP2) (Klassen *et al*. 2004), thereby permitting internalisation. While there is no evidence of direct association between megalin and membrane-bound proteoglycans bearing GAG chains, the two share the same microenvironments during ligand sorting and cell matrix adhesion (Wunderlich *et al*. 2010). It is known that Cu^2+^ increases 2-fold in the circulation during pregnancy and Zn^2+^ is an important signalling cation, reviewed (Chen *et al*. 2024); for example, Zn^2+^ sparks are the first marker of fertilisation, reviewed (Woodruff 2026). Moreover, the concentration of Zn^2+^ is highest in the brain, where a number of important functions have been identified and it has been the subject of investigation in neurodegenerative diseases, reviewed (Krall, Tzounopoulos, and Aizenman 2021). Therefore, the present data open up unheralded prospects for the control of HS-binding protein activities by CS, DS and HA upon coordination of cations in selected cells and tissues relevant to development, homeostasis and disease.

## Material and Methods

### Recombinant FGFs

FGF2, His-FGF4, His-FGF10 were expressed and purified as previous described (Ke *et al*. 1992, Sun *et al*. 2015, Li *et al*. 2016). All proteins were expressed in C41 (DE3) cells and induced with 1 mM isopropyl 1-thio-ß-D-galactopyranoside (IPTG) at 37°C for three hours for FGF2 and at 18°C for overnight for His-FGF4 and His-FGF10. Soluble protein acquired by centrifugation after cell breakage was applied to a heparin affinity column (1 mL HiTrap Heparin HP, GE Healthcare) and eluted with 1 M NaCl in 50 mM Tris-Cl buffer, pH 7.4.

### Glycosaminoglycans (GAGs) and preparation of their cation forms

Porcine heparin (17 kDa average molecular mass) and HA (100 kDa average molecular mass) were purchased from Sigma (UK). CS and (DS (41 kDa average molecular mass) were from Iduron (UK). The GAGs were prepared at a stock solution of 200 µM in water.

The cations (Na^+^, K^+^, Ca^2+^, Mg^2+^, Cu^2+^, Zn^2+^) coordinated GAGs (HA, CS, DS) were obtained by ion-exchange chromatography, as described for heparin derivatives (Rudd *et al*. 2007). A 3 mL to 5 mL column of 50W-X8 Dowex cation-exchange resin (Bio-Rad, UK) was washed with a 20-fold column volume of 1 M of the appropriate cation salt solution to saturate it. Following washing with 10 column volumes of water, GAG was then applied to the cation loaded column and collected in the flow-through; in the case of coloured metal salts, the loss of colour in the top ∼1 mm of the gel bed was observed, indicative of coordination of the metal cation by the GAG. The flow through fractions were freeze-dried. The amount of cation-coordinated GAG recovered was measured using the carbazole assay, which determines the uronic acid content, using heparin as a standard. Fifty µL of a series of dilutions of the cation-coordinated GAG were added to a 96-well-plate, and then 200 μL H_2_SO_4_ was added. After incubation at 98 °C for 20 min, samples were allowed to cool to room temperature over 10 min, and then 20 μL 1.25 mg/mL carbazole dissolved in ethanol was added, followed by a further incubation at 98 °C for 10 min. Once samples had cooled, the absorbance was measured at 535 nm, with a heparin standard curve enabling quantification.

### DSF

A StepOnePlus Real-Time PCR machine was used for DSF assays, as described (Li *et al*. 2016). FGFs (5 µM) alone or with 10 µM GAGs and their cations coordinated forms in phosphate-buffered saline (PBS, NaCl 137 mM, KCl 2.7 mM, Na_2_HPO_4_ 10 mM, KH_2_PO_4_ 1.8 mM) were added to a Fast Optical 96 Well Reaction plate with freshly prepared Sypro Orange dye (both Life Technologies, UK) on ice. The plate was sealed with Optical Adhesive Film (Life Technologies) and DSF performed in the RT-PCR instrument with thermal ramping between 25 °C and 95 °C in 0.3 °C step intervals. Data analysis for calculating the first derivatives of the melting curves was achieved with Origin 2016 (OriginLab Corp., Northampton, UK). Duplicate experiments for each sample with triplicate wells were performed and analysed. The mean melting temperature Tm and the standard deviation (SD) were calculated based on the six repeats. Data were normalized as: [Tm χ -Tm PBS]/[Tm hep -Tm PBS] was calculated as described (Uniewicz *et al*. 2010, Li *et al*. 2016).

### Circular Dichroism Spectroscopy

Circular dichroism spectra of HA, CS and DS, and their six cation forms (Na^+^, K^+^, Ca^2+^, Mg^2+^, Cu^2+^, Zn^2+^) were acquired on a J-1100 spectrometer (JASCO UK Ltd). GAGs at the concentration stated in the figure legend in phosphate buffer (15.3 mM Na_2_HPO_4_, 2.2 mM NaH_2_PO_4_, pH 7.4) were loaded into a path length 0.02 cm cuvette and the spectrum range was from 180 nm to 260 nm. The CD spectra of FGF2 (0.5 mg/mL) alone or with GAGs and its different cation forms at a 1:1 molar ratio were similarly acquired. In these experiments the spectrum of the GAG alone was subtracted and then analysed with DichroWebGit, which uses the SELCON3 algorithm and the SP175 and SMP180 datasets (GitHub, n.d.).

### Rama27 cell culture and proliferation assays

Rama 27 cells (Rudland, Twiston Davies, and Tsao 1984) were cultured at 37 °C, 10 % (v/v) CO_2_ in routine medium (RM): Dulbecco’s modified Eagle’s medium (DMEM) high glucose (Thermo Fisher, UK) containing 10 % (v/v) foetal bovine serum (FBS) (LSP, UK), 4 mM L-glutamine, 100 units/mL of penicillin and 100 µg/mL streptomycin (all Thermo Fisher, UK), 50 ng/mL insulin (Sigma-Aldrich), and 50 ng/mL hydrocortisome (Sigma-Aldrich). For cell proliferation assays, 5,000 Rama 27 cells in 0.1 mL routine culture medium per well were cultured for 1 day in a 96-well-plate, washed twice with PBS, and placed in step down medium (SDM; DMEM high glucose with 4 mM L-glutamine, 100 units/mL of penicillin and 100 µg/mL streptomycin, 250 µg/ml bovine serum albumin (A7030, Sigma-Aldrich)) with the additions specified in the figure legends. MTT (10 µL, Sigma-Aldrich) was added to each well and incubated for 2 hours at 24 h intervals. The medium was aspirated, and 150 µL DMSO was added for 30 minutes and the absorbance in the wells was measured at 540 nm and 640 nm.

## Abbreviations

CD: circular dichroism,
CS/DS: chondroitin sulfate/dermatan sulfate,
DMEM: Dulbecco’s minimal Eagle Medium,
DMSO: dimethyl sulfoxide,
DSF: differential scanning fluorimetry,
FBS: foetal bovine serum,
FGF: fibroblast growth factor,
FGFR1: fibroblast growth factor receptor 1,
GAG: glycosaminoglycan,
HA: hyaluronic acid,
HS: heparan sulfate,
IPTG: isopropyl 1-thio-ß-D-galactopyranoside,
KS: keratan sulfate,
MTT: 3--2,5-diphenyltetrazolium bromide,
Rama: rat mammary,
SRCD: synchrotron radiation circular dichroism.

## Data availability statement

The original data are available from the authors.

## Footnotes

*Present addresses

Yong Li, Centre for Automated Protein Research and Innovation (CAPRI), Liverpool Shared Research Facilities, University of Liverpool, MerseyBio Building, Crown Street, Liverpool | L69 7ZB, UK

Oliver McClurg, Department for Women and Children’s Health, Institute for Life Course and Medical Sciences, University of Liverpool, Liverpool, L697ZX, UK

Dunhao Su, Inter Scientific Ltd, Unit 29, Spindus Road, Speke Hall Industrial Estate, Liverpool, L24 1YA, UK

Shuji Chang, Department of Chemical Engineering, University of Waterloo, 200 University Ave W, Waterloo, ON N2L 3G1, Canada.

