## Supplementary figures 1 to 7 for "Cations modify interactions between the glycosaminoglycans hyaluronic acid, chondroitin and dermatan sulfate, and fibroblast growth factors"

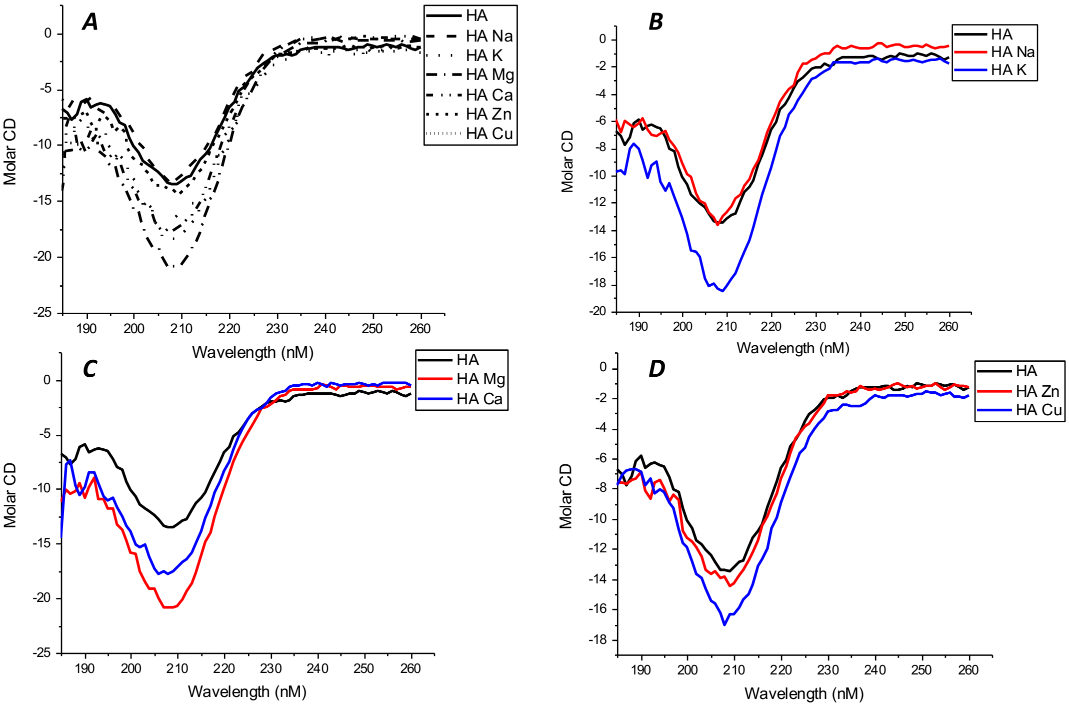


**Figure S1. CD spectra of different cation forms of HA.** CD spectra were recorded on J-1100 spectrometer between 180 and 260 nm of six cation forms ($Na^+$, $K^+$, $Ca^{2+}$, $Mg^{2+}$, $Cu^{2+}$, $Zn^{2+}$) of HA (2mg/mL). Data in (A) is Fig. 1A, and is depicted separately in panels B-D.

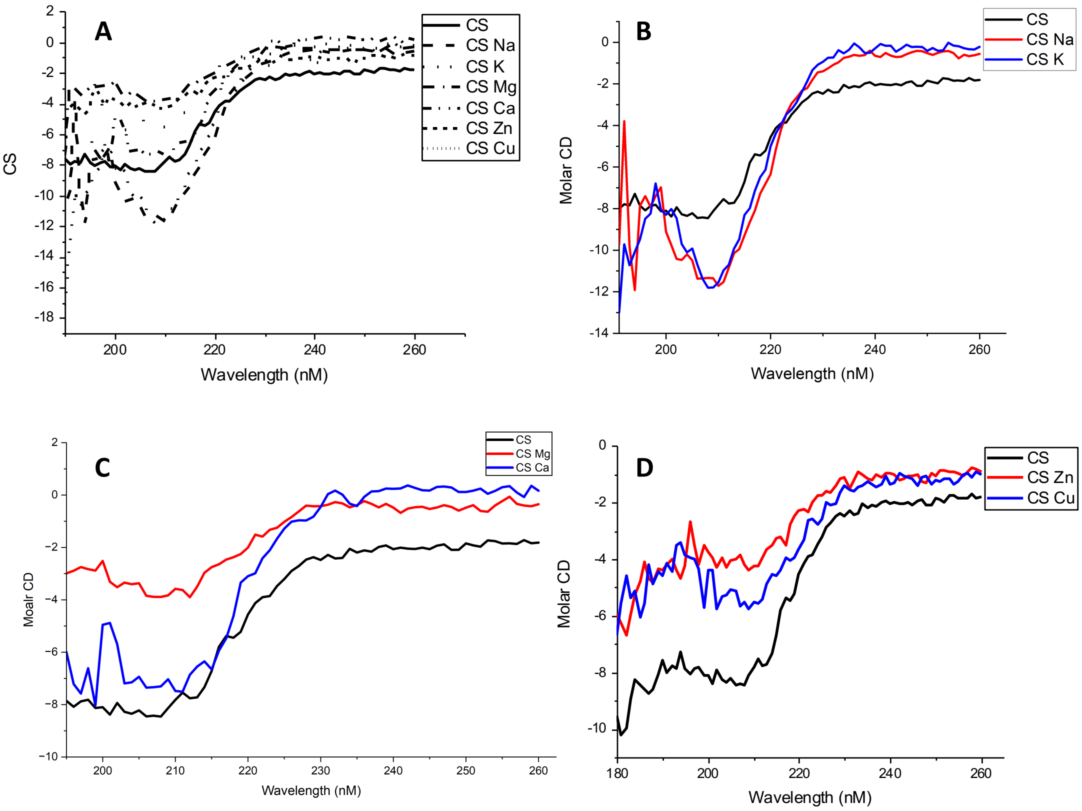


**Figure S2. CD spectra of different cation forms of CS.** CD spectra were recorded on J-1100 spectrometer between 180 and 260 nm of six cation forms ($Na^+$, $K^+$, $Ca^{2+}$, $Mg^{2+}$, $Cu^{2+}$, $Zn^{2+}$) of CS (6 mg/mL). Data in (A) is Fig. 1C, and is depicted separately in panels B-D.

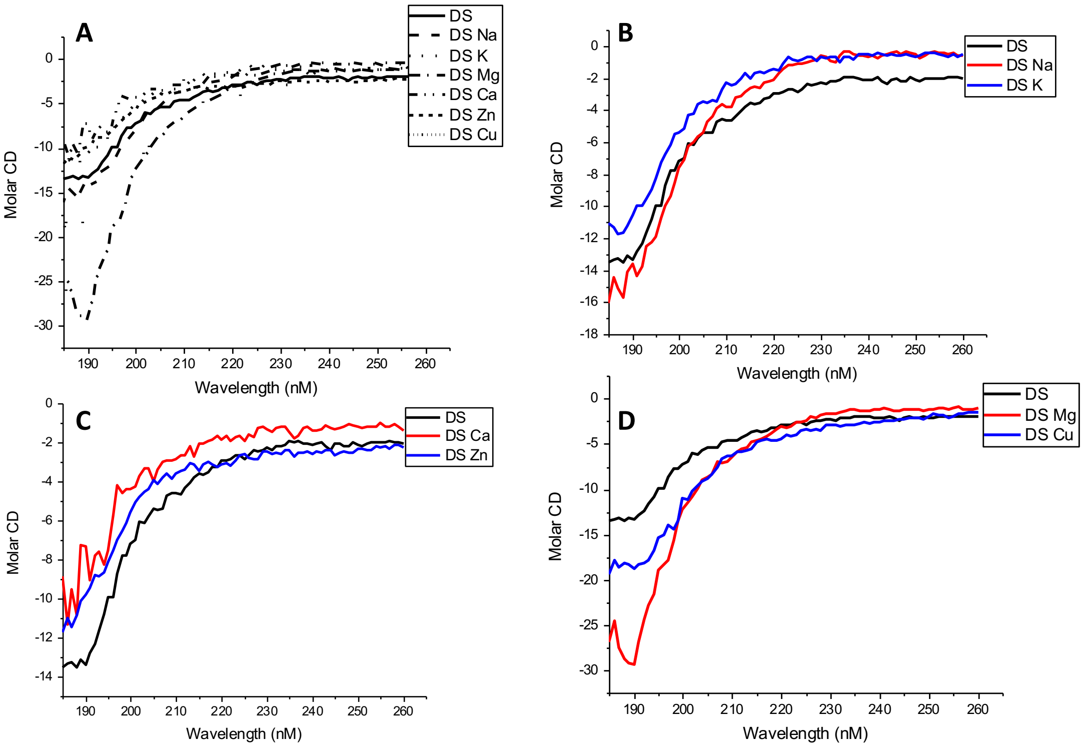


**Figure S3. CD spectra of different cation forms of DS.** CD spectra were recorded on J-1100 spectrometer between 180 and 260 nm of six cation forms ($Na^+$, $K^+$, $Ca^{2+}$, $Mg^{2+}$, $Cu^{2+}$, $Zn^{2+}$) of DS (2 mg/mL). Data in (A) is Fig. 1B, and is depicted separately in panels B-D.

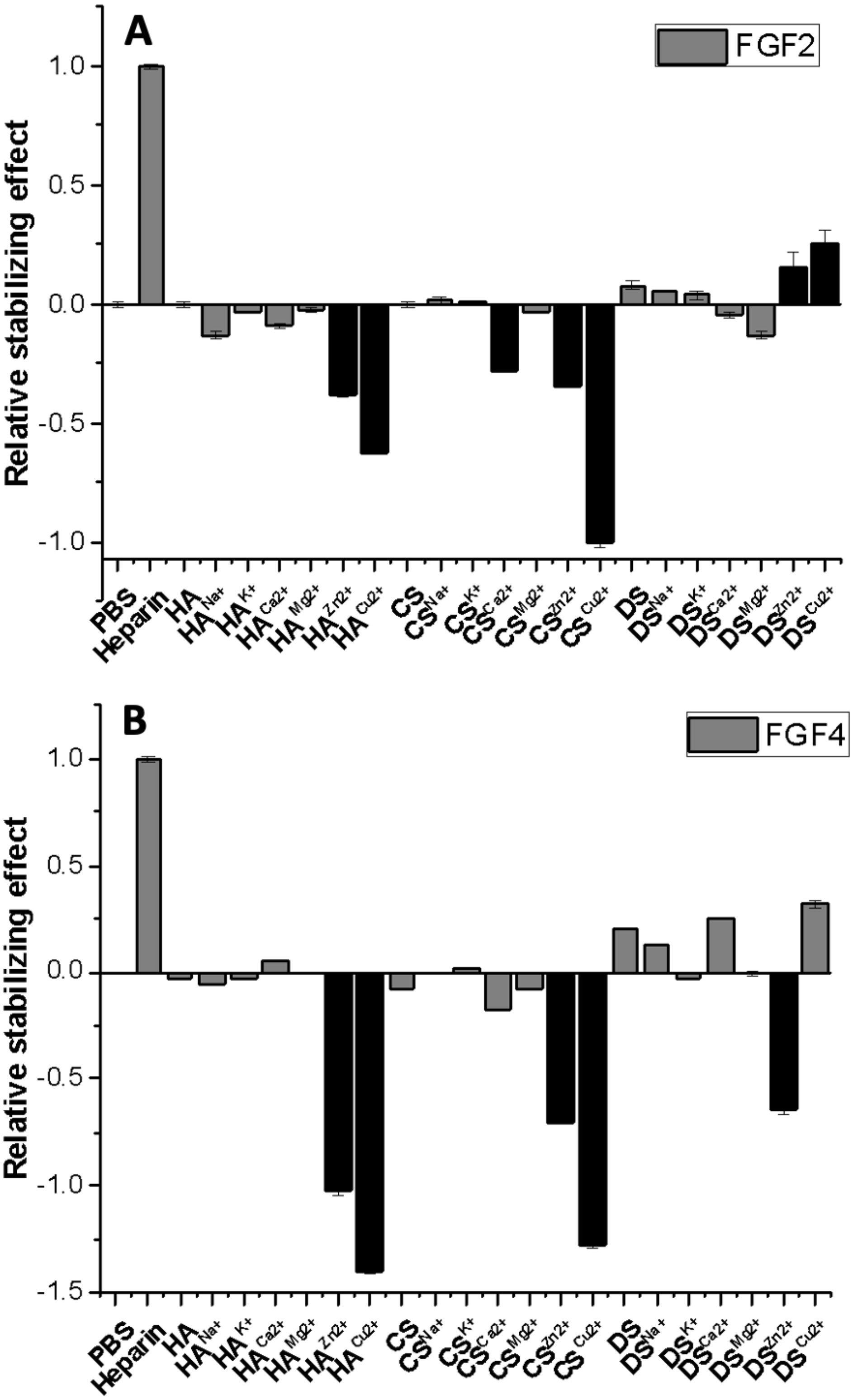

A
FGF2
Relative stabilizing effect
1.0
0.5
0.0
-0.5
-1.0
PBS
Heparin
HA
$HA^{Na+}$
$HA^{K+}$
$HA^{Ca2+}$
$HA^{Mg2+}$
$HA^{Zn2+}$
$HA^{Cu2+}$
CS
$CS^{Na+}$
$CS^{K+}$
$CS^{Ca2+}$
$CS^{Mg2+}$
$CS^{Zn2+}$
$CS^{Cu2+}$
DS
$DS^{Na+}$
$DS^{K+}$
$DS^{Ca2+}$
$DS^{Mg2+}$
$DS^{Zn2+}$
$DS^{Cu2+}$
B
FGF4
Relative stabilizing effect
1.0
0.5
0.0
-0.5
-1.0
-1.5
PBS
Heparin
HA
$HA^{Na+}$
$HA^{K+}$
$HA^{Ca2+}$
$HA^{Mg2+}$
$HA^{Zn2+}$
$HA^{Cu2+}$
CS
$CS^{Na+}$
$CS^{K+}$
$CS^{Ca2+}$
$CS^{Mg2+}$
$CS^{Zn2+}$
$CS^{Cu2+}$
DS
$DS^{Na+}$
$DS^{K+}$
$DS^{Ca2+}$
$DS^{Mg2+}$
$DS^{Zn2+}$
$DS^{Cu2+}$

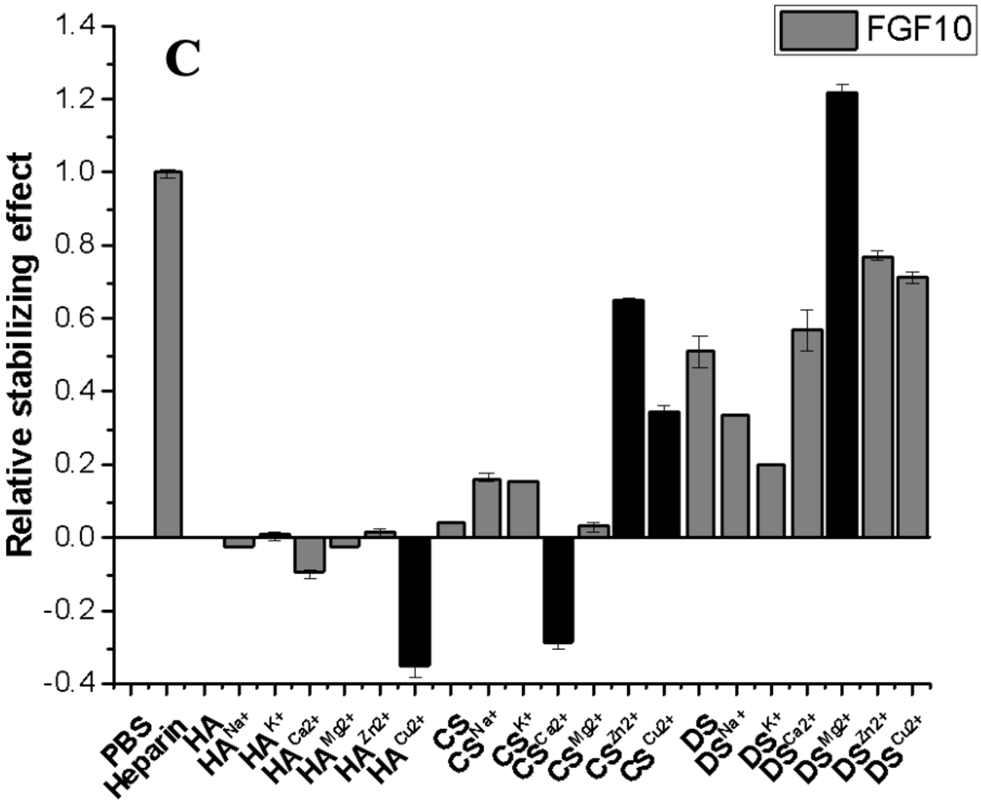


**Figure S4. Differential scanning fluorimetry (DSF) analysis of FGF2, FGF4 and FGF10 in the presence of different cation forms of HA, CS and DS.** DSF of 5 µM FGF2, FGF4 and FGF10 was performed in the presence of heparin and the cation forms ($Na^{+}$, $K^{+}$, $Ca^{2+}$, $Mg^{2+}$, $Cu^{2+}$, $Zn^{2+}$) of HA, CS and DS (all 10 µM). The thermal stabilization relative to the PBS control (= 0) and heparin (= 1) was calculated. The effects of the $Cu^{2+}$, $Zn^{2+}$ cation forms are reported in Fig. 2. Panel A FGF2, panel B FGF4, panel C FGF10. Results are the mean±SD of triplicates from two experiments. The data for the $Cu^{2+}$, $Zn^{2+}$ cation forms are reported in Fig. 2.

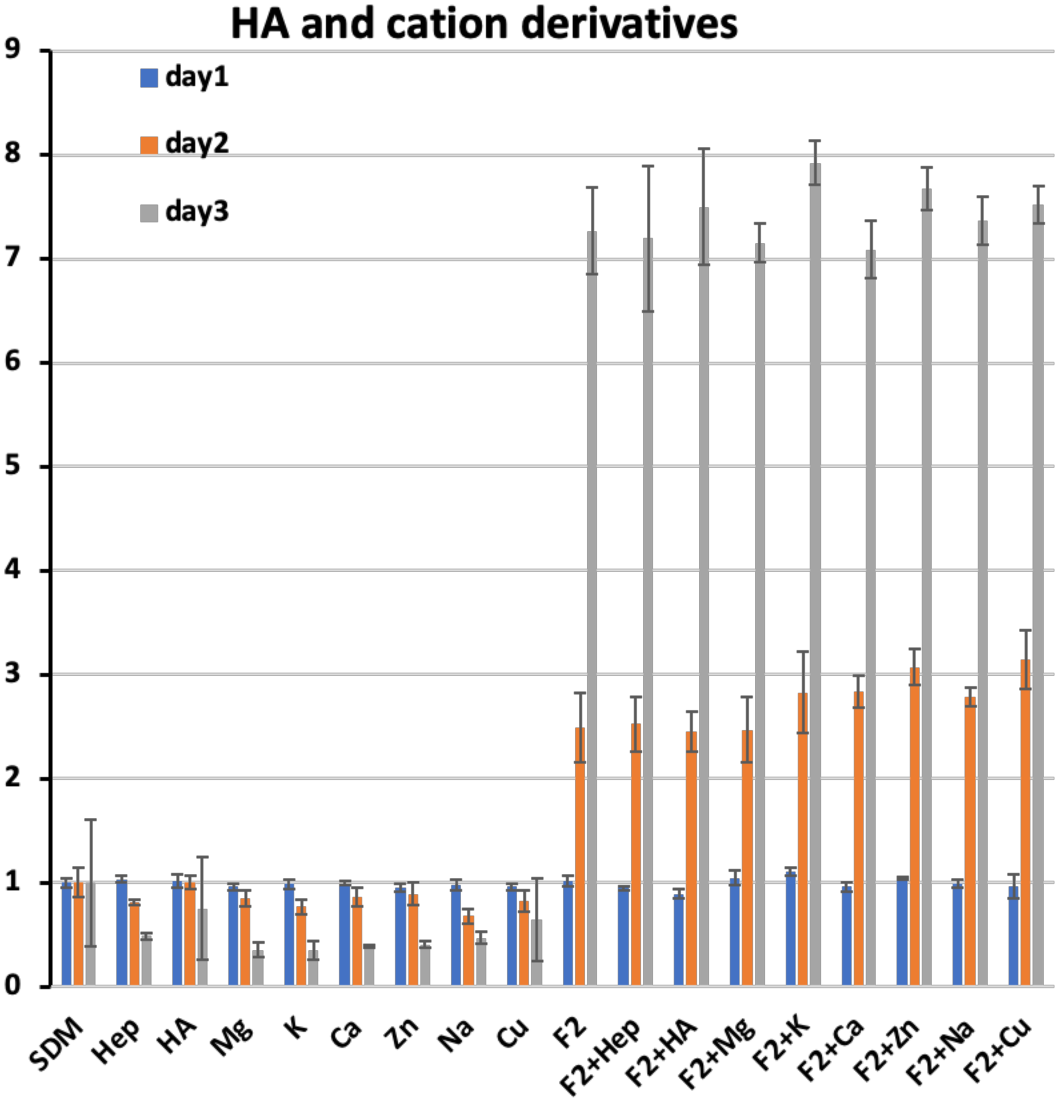


**Figure S5. Proliferation of Rama 27 fibroblasts in the presence of FGF2, HA and cation derivatives of HA.** Rama 27 cells were seeded into 96 well plates (5,000 cells in 100 µL) and cultured for 1 day. Cells were then washed twice with PBS, and 100 µL SDM added along with 10 ng/mL FGF2 (F2). CS and its cation (22 µg/mL), or heparin (hep, 22 µg/mL). MTT reduction was measured at this time (day 1), and then 24 h (day 2) and 48 h (day 3) later, by adding 10 µL MTT to each well. After 2 h incubation the medium aspirated and 150 µL DMSO was added for 30 min. The absorbance was then read at 540 nm and 640 nm. The absorbance of cells grown in SDM alone treated was set to 1, and the fold difference of the treatments were calculated as fold change to this baseline.

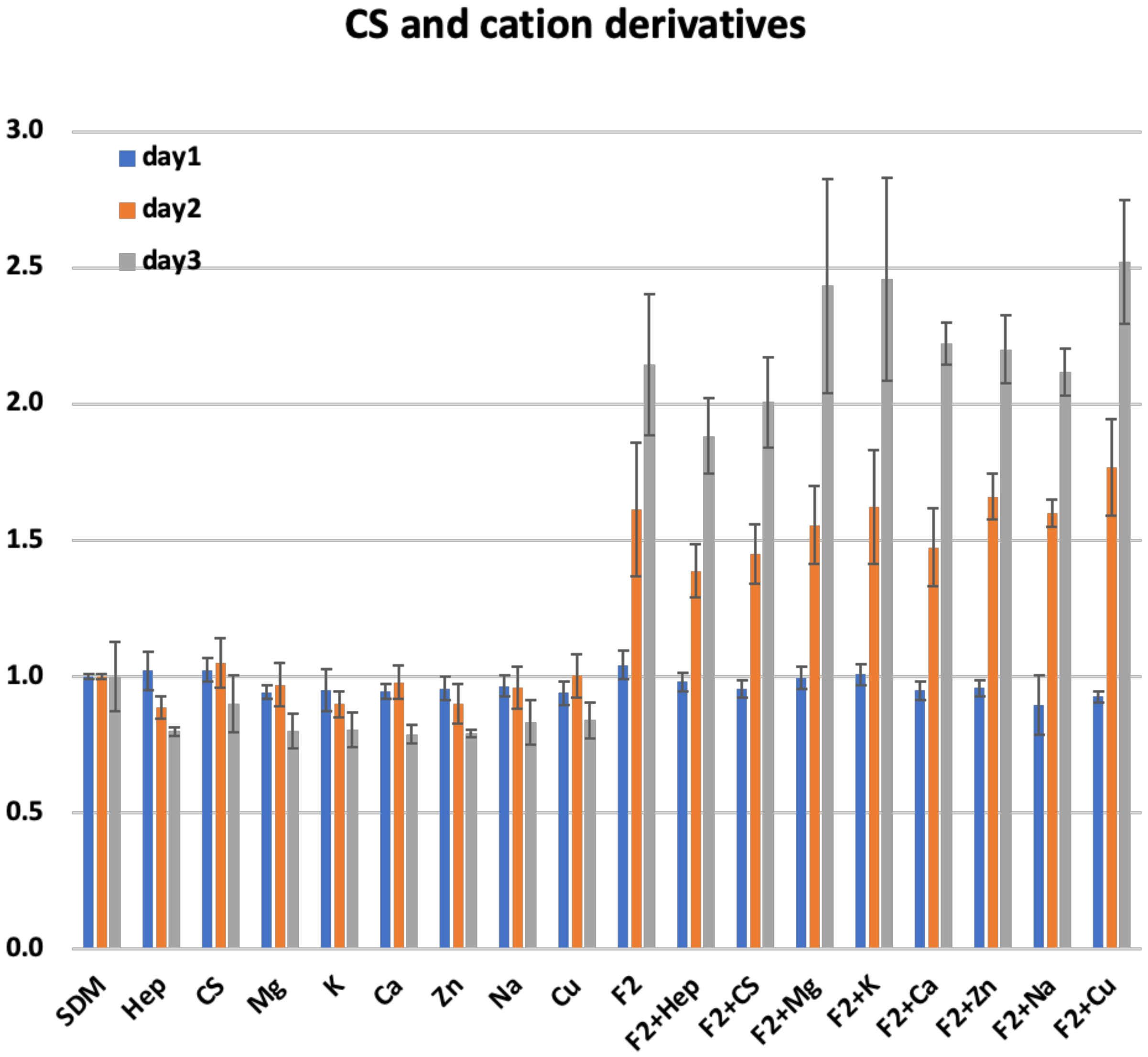


**Figure S6. Proliferation of Rama 27 fibroblasts in the presence of FGF2, CS and cation derivatives of CS.** Rama 27 cells were seeded into 96 well plates (5,000 cells in 100 µL) and cultured for 1 day. Cells were then washed twice with PBS, and 100 µL SDM added along with 10 ng/mLFGF2 (F2), CS and its cation derivatives (22 µg/mL), or heparin (hep, 22 µg/mL). MTT reduction was measured at this time (day 1), and then 24 h (day 2) and 48 h (day 3) later, by adding 10 µL MTT to each well. After 2 h incubation the medium was aspirated and 150 µL DMSO was added for 30 min. The absorbance was then read at 540 nm and 640 nm. The absorbance of cells grown in SDM alone treated was set to 1, and the fold difference of the treatments were calculated as fold change to this baseline.

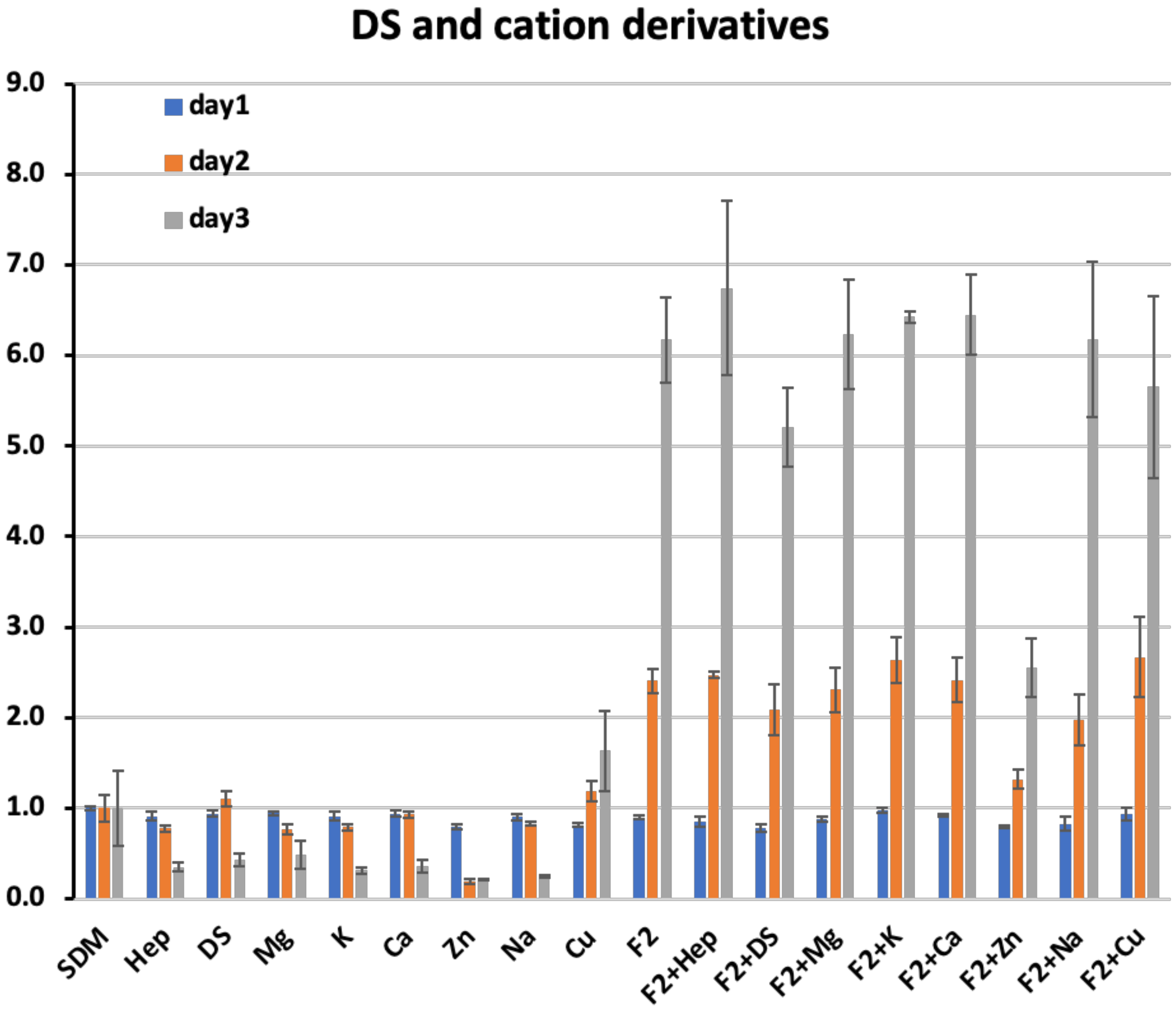



**Figure S7. Proliferation of Rama 27 fibroblasts in the presence of FGF2, DS and cation derivatives of DS.** Rama 27 cells were seeded into 96 well plates (5,000 cells in 100 µL) and cultured for 1 day. Cells were then washed twice with PBS, and 100 µL SDM added along with 10 ng/mLFGF2 (F2), DS, its cation derivatives (22 µg/mL) or heparin (hep, 22 µg/mL). MTT reduction was measured at this time (day 1), and then 24 h (day 2) and 48 h (day 3) later, by adding 10 µL MTT to each well. After 2 h incubation the medium was aspirated and 150 µL DMSO was added for 30 min. The absorbance was then read at 540 nm and 640 nm. The absorbance of cells grown in SDM alone treated was set to 1, and the fold difference of the treatments were calculated as fold change to this baseline.
